# Cortical neurons occupy a fractional-order continuum around the perceptron limit

**DOI:** 10.64898/2026.12.09.772695

**Authors:** Erick Olivares, Stefan Mihalas, Fidel Santamaría

## Abstract

Most artificial neuron models belong to one of two limit cases: static units, whose input directly determines their state, and first-order dynamical units, whose input drives the rate of change of the state. Fractional calculus transforms this discrete distinction into a continuum. Here, we introduce the Fractional Generalized Firing Rate (F-GFR) neuron, *D*^*α*^*h* = −*λh* + *aI, f* = *g*(*h*), with *α ∈* ℝ the fractional order, *λ* the leak rate, *a* the input gain term, and *g* a differentiable non-linear transform that determines the firing rate, *f*. The model reduces to a perceptron-like unit when *α* = 0 and to a first-order leaky integrator when *α* = 1. We fitted the F-GFR to 1,856 whole-cell recordings of cortical neurons from the Allen Cell Types Database. For comparison, we used prior fits of the neurons with the 19-parameter Generalized Firing Rate (GFR) model. Performance was quantified using the explained variance ratio (EVR). At a time scale of 20 ms, the F-GFR had an EVR *>* 0.5 in 1,234 neurons, compared with 1,217 neurons for GFR. Among neurons with EVR > 0.5, the mean EVR was 0.70 for F-GFR and 0.76 for GFR. The fitted derivative orders were concentrated near zero, with 91% of neurons satisfying |*α*| *<* 0.20 and a median value of 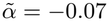. Excitatory neurons exhibited more negative derivative orders than inhibitory neurons (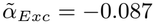 versus 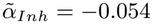), and more negative orders were associated with stronger spike-frequency adaptation (Spearman *r*_*s,Exc*_ = −0.61 and *r*_*s,Inh*_ = −0.54). The predominance of derivative orders near zero suggests that cortical neurons are closer to the perceptron-like limit with small deviations from *α* = 0 sufficient to capture the long-range temporal dependencies observed in neuronal firing patterns. Interestingly, our results show that most cortical neurons are characterized by differentiator-like responses (*α <* 0), with the rest showing integrator-like responses (*α >* 0), placing biological neurons on a continuum of fractional-order dynamics.

## I. Introduction

Neurons in machine learning come in two kinds. In a perceptron unit, the input sets the internal state directly, *h*(*t*) = *aI*(*t*), and the output is a static nonlinearity of it; this is the unit of multilayer perceptrons [1] and most deep networks. In a leaky integrator, the input sets the first derivative of the state, 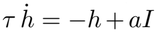 this is the unit of continuous-time recurrent neural networks (CTRNNs) [2] and leaky integrate-and-fire (LIF) spiking networks [3], [4]. The choice between the two is usually made by the modeler, not by the data, and it is binary: a unit either has some memory through a first-order differential equation or has no memory at all.

Biological neurons need not respect this dichotomy. Spike-frequency adaptation, subthreshold integration and channel kinetics follow power laws spanning milliseconds to seconds [5]–[8], and neocortical pyramidal neurons were shown to act as fractional differentiators of their input [5]. Fractional-order derivatives, *D*^*α*^ with *α ∈* ℝ, interpolate continuously between the two families: *D*^0^ is the identity and gives a perceptron unit, *D*^1^ is the ordinary derivative and gives a leaky integrator, and non-integer orders give power-law memory in between. Fractional dynamics have been used in single-neuron models [7], [9], in spiking networks for control [10] and machine learning [11], and in memcapacitive neuromorphic devices [12]. Despite growing interest in fractional-order neural computation, a fundamental question remains unanswered: what fractional order best describes real neurons?

The Generalized Firing Rate (GFR) model of Yeung et al. [13] provides a differentiable firing-rate description of more than 1,000 neurons from the Allen Cell Types Database, using a bank of *n* exponential filters with fixed timescales. Here we replace the filter bank with a single fractional operator whose order is learned, and ask a simple question of the data: *where do cortical neurons sit between the perceptron unit and the leaky integrator?* Our contributions are:

- The F-GFR neuron, a three-parameter, fully differentiable firing-rate model in which the derivative order *α* is trained by backpropagation together with the input gain and the firing threshold (Section II).
- Fits to 1,821 Allen Cell Types neurons, 1,234 of them with explained variance ratio (EVR) *>* 0.5, at an accuracy close to the GFR model with six times fewer parameters (Table I).
- The fitted fractional orders are small and mostly negative, so that the neuron acts as a fractional differentiator of its input.
- The fractional order separates excitatory from inhibitory neurons and correlates with spike-frequency adaptation (Figs. 4–5).
- Cortical neurons are far from the leaky integrator model.

**TABLE 1.** GFR vs. F-GFR at the 20 ms bin.

| **Model** | **Cells (EVR > 0.5)** | **Mean EVR** | **Learnable params** |
|---|---|---|---|
| GFR | 1217 / 1821 | 0.760 | 19 |
| F-GFR | 1234 / 1821 | 0.700 | 3 |

EVR on the held-out Noise 2 protocol for the 1,821 cells fitted by both models. Mean over cells with EVR > 0.5.

## II. The Fractional GFR Neuron

### A. From GFR to F-GFR

The GFR [13] model computes the firing rate as 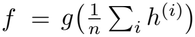 where *n* hidden states follow 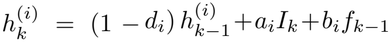, with decay rates 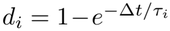 set by a fixed grid of timescales *τ*_*i*_ *∈* [20 ms, 2 s]. With Δ*t* = 20 ms bins, *n* = 8, so GFR learns 16 filter weights (*a*_*i*_, *b*_*i*_) plus three activation parameters (19 parameters).

F-GFR replaces the filter bank with one state that obeys a fractional differential equation,

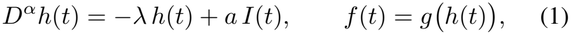

where *I* is the injected current, *a >* 0 the input gain, *λ* = 0.5 a fixed leak rate (per 20 ms bin; Section III-B), and *α∈*ℝ the learnable derivative order.

### B. Grünwald-Letnikov discretization

With time measured in units of one 20 ms bin, the Grünwald-Letnikov (GL) operator [14] is 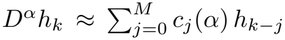 with *c*_0_ = 1 and *c*_*j*_ = *c*_*j−*1_ (*j*−1 −*α*)*/j*. Substituting into Eq. (1) gives the explicit update

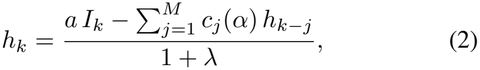

with the memory truncated at *M* = 100 steps (2 s). For *α* = 0 all *c*_*j≥*1_ vanish and Eq. (2) is memoryless; for *α* = 1 only *c*_1_ = −1 survives and it reduces to the backward-Euler leaky integrator.

The firing rate is

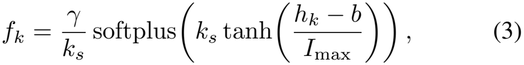

a smoothed *γ* ReLU(tanh(·)) with a fixed sharpness *k*_*s*_ = 20 (not learned), which keeps a gradient below threshold. The maximum firing rate *γ* and the current scale *I*_max_ are read from each cell’s recordings; the threshold *b* is learned.

### C. Differentiability and parameter count

The coefficients are computed as a cumulative product, 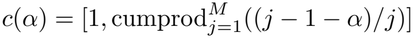, so the gradient with respect to *α* flows through the whole memory kernel during backpropagation through time. The gain is parameterized as *a* = softplus 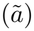 to keep it positive. F-GFR has three learnable parameters (*a, α, b*) and one hidden state, against 19 parameters and eight hidden states for GFR.

### D. The order as a continuum of neuron types

Eq. (1) contains both families of artificial neurons as special cases (Fig. 1):

- *α* = 0: *h* = *aI/*(1 + *λ*). The state follows the input instantly and the unit is a static perceptron [1] with activation *g* (Fig. 1, black).
- 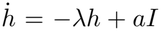 a first-order leaky integrator with time constant 1*/λ* = 2 bins (40 ms), as in CTRNN units [2] and LIF membranes [3] (Fig. 1, red).
- 0 *< α <* 1: fractional integration with power-law memory. Following a step input, the state rises rapidly and then continues to evolve over long timescales, reflecting a continuum of memory between the perceptron and leaky-integrator limits (Fig. 1, green).
- *α <* 0: the dynamics become differentiator-like. The state exhibits a strong transient response to changes in the input, followed by a power-law relaxation toward a lower steady level. Positive and negative transients emerge at stimulus onset and offset, respectively, resembling the adaptive responses observed in cortical neurons [8] (Fig. 1, blue).

**Fig 1.**
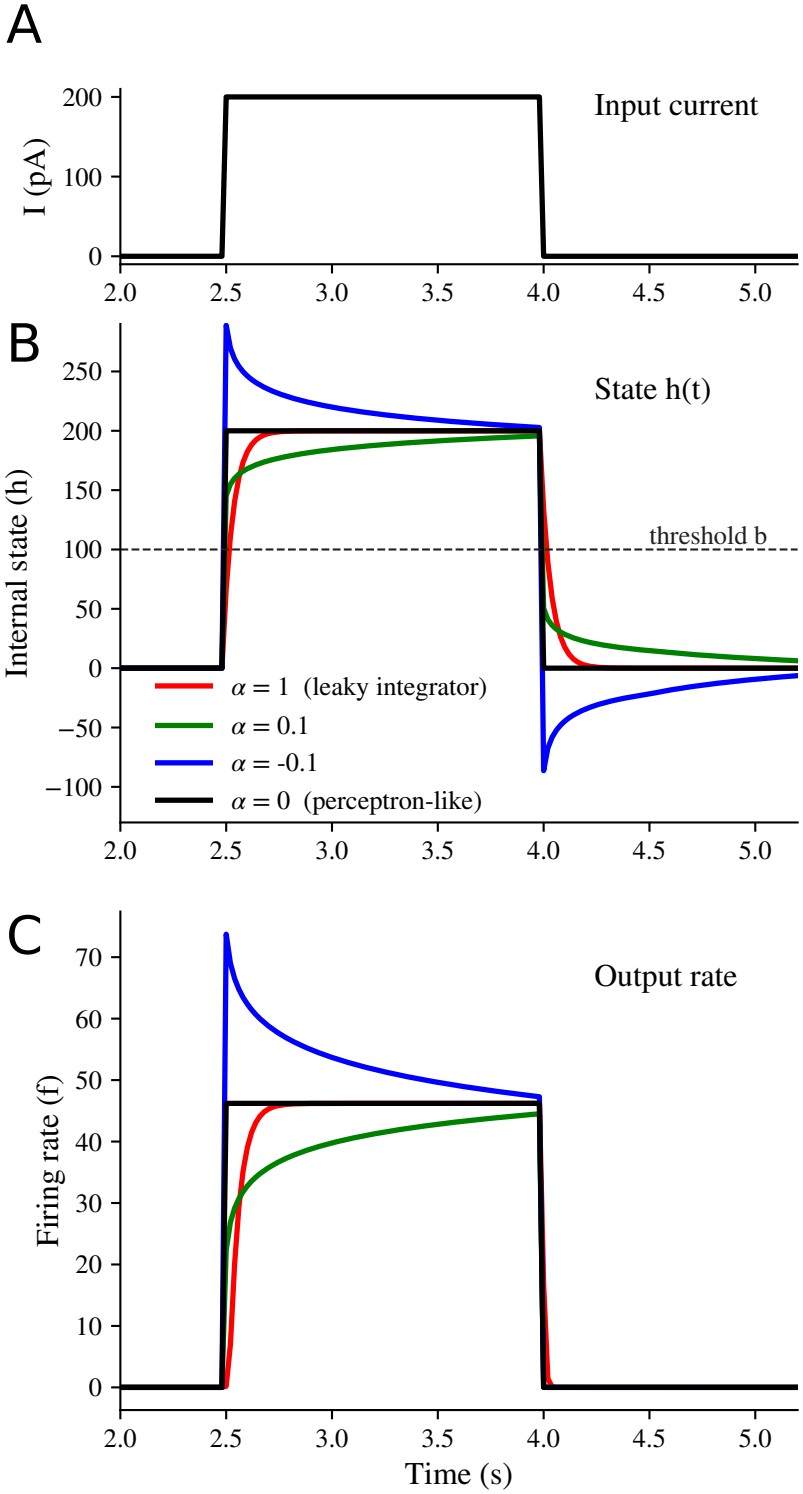
The derivative order interpolates between neuron types. **(A)** Step current (200 pA, 1.5 s). **(B)** Internal state *h*(*t*) of the F-GFR neuron and **(C)** its firing rate for *α* = 1 (leaky integrator, red), *α* = 0.1 (fractional integration, green), *α* = 0 (static, perceptron-like, black) and *α* = *−* 0.1 (fractional differentiation, blue). Dashed line in (B) is the activation threshold *b* = 100. Simulated with 20 ms bins, *λ* = 0.5, and the input gain *a* is set for each *α* so that the steady state under constant input is *h* = *I*.

A single learnable scalar therefore moves the neuron continuously from leaky integrator, through perceptron, to fractional differentiator. Previous fractional neuron models restrict the order to 0 *< α* ≤ 1, between the static unit and the leaky integrator [7], [11]; allowing *α <* 0 extends the continuum to fractional differentiation.

## III. METHODS

### A. Experimental data

We used whole-cell patch-clamp recordings of mouse and human cortical neurons from the Allen Cell Types Database [4], [15], preprocessed as in [13]. Spike trains were binned into firing rates at Δ*t* = 20 ms, which matches the integration window of downstream reader neurons [16] and the gamma-band cycles of a few tens of milliseconds that organize communication between cortical areas [17]. Long Square, Ramp and Noise 1 sweeps were used for training, Noise 1 also for validation, and the held-out Noise 2 sweeps for testing. Cell class was assigned from the Cre line: Htr3a, Ndnf, Vip, Sst and Pvalb lines as inhibitory; Cux2, Nr5a1, Scnn1a, Rorb, Ntsr1 and Rbp4 lines as excitatory. The adaptation index is the Allen <monospace>ef__adaptation</monospace> feature.

### B. Fitting

For each cell, the activation *g* was first fitted to the response to current steps, then all three parameters were trained jointly. Each F-GFR model was trained by minimizing the Poisson negative log-likelihood of the spike counts with Adam [18], using three stages with decreasing learning rate (10^*−*2^, 5 × 10^*−*3^, 10^*−*3^). The initial fractional order *α* was drawn uniformly from [0.2, 0.8], and the gain was set from it so that the steady state under constant input equals the input. The fit was repeated five times per cell with different random seeds, and the repetition with the highest Noise 1 (validation) EVR was kept, so that model selection never uses the test protocol.

Accuracy was measured on Noise 2 with the explained variance ratio (EVR), computed as in [4] but on the 20 ms bin-averaged firing rates [13]. EVR divides the variance of the recorded sweeps explained by the model by that explained by their trial average, so it discounts trial-to-trial variability.

GFR fits at 20 ms were taken from [13]. The leak rate was fixed at *λ* = 0.5 after fitting all cells with *λ ∈* { 0.05, 0.5, 1}, comparing them on Noise 1, the median EVR was 0.558, 0.596 and 0.595, respectively.

## IV. Results

### A. Three parameters capture most cortical variability

To compare the two models on the same population, we restricted the comparison to the 1,821 neurons fitted by both with a finite test EVR (Table I). F-GFR reached an EVR above 0.5 at 20 ms in 1,234 of them (68%), with a mean EVR of 0.700, compared with 1,217 (67%) and a mean of 0.760 for GFR. On the 1,028 neurons where both models exceed 0.5, the mean EVR is 0.720 for F-GFR and 0.779 for GFR.

F-GFR thus predicts as many neurons as GFR with 3 learnable parameters instead of 19 and a single hidden state instead of eight, at the cost of a somewhat lower accuracy on the cells both models fit well. Without the EVR cutoff, over all cells with a finite Noise 2 EVR at 20 ms, the mean EVR is 0.534 for GFR (1,823 cells) and 0.578 for F-GFR (1,855 cells). The higher F-GFR mean comes from fewer failed fits: GFR reaches an EVR below 0.1 in 481 cells and F-GFR in only 39, and in 190 of the cells where GFR fails F-GFR exceeds 0.5. With three parameters, F-GFR is thus also more reliable to fit.

### B. Cortical neurons are near-perceptron fractional differentiators

The fitted orders show that neurons cluster much closer to zero (perceptron-like) than to one (leaky integrator) (Fig. 2B). The median is *α* = −0.068 (interquartile range −0.124 to −0.016), 63% of cells have |*α*| *<* 0.1 and 91% have |*α*| *<* 0.2. Although every fit was initialized between 0.2 and 0.8, the well-fitted cells did not approach the leaky-integrator regime: only 12 of the 1,234 cells ended above *α* = 0.2. The best-fitted cells lie closest to zero: the 113 cells (9%) with EVR *>* 0.9 have a median order of −0.029 (interquartile range −0.057 to 0.001; Fig. 2A). At the 20 ms resolution used here, cortical neurons therefore behave much closer to perceptron units with a small amount of power-law memory than to first-order leaky integrators.

**Fig 2.**
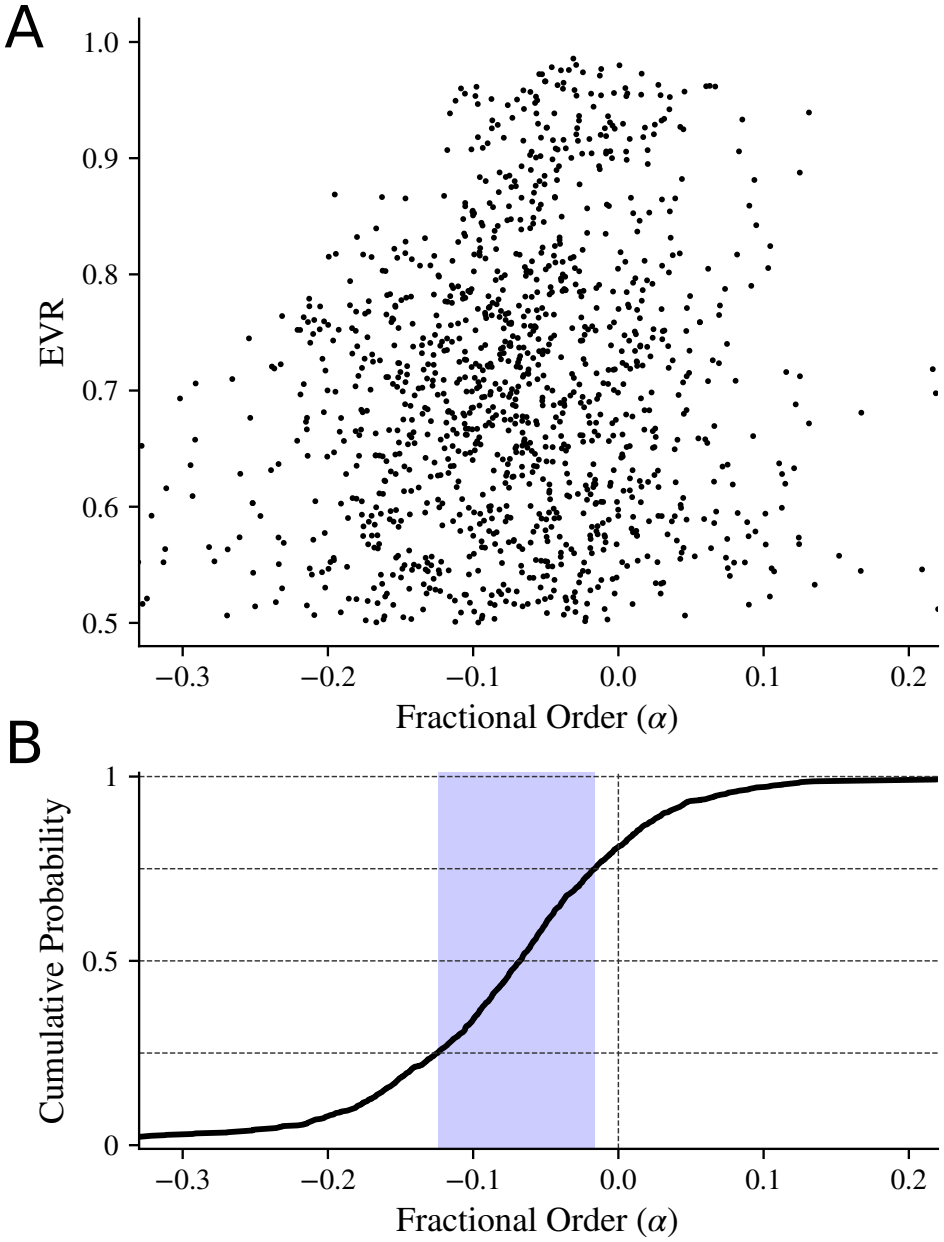
Fitted fractional orders of the 1,234 neurons with EVR *>* 0.5 (20 ms, Noise 2). **(A)** EVR of each neuron against its fitted order *α*, the best-fitted neurons concentrate near *α* = 0. **(B)** Cumulative distribution of *α*, the shaded band marks the interquartile range (*−*0.124 to *−*0.016; median *−*0.068). A few cells fall outside the plotted range.

The deviations from zero are biased toward negative orders, 81% of the cells have *α <* 0, most of them above −0.3 (37 cells lie below, down to −0.82). For these cells the neuron behaves as a fractional differentiator of its input (Section II-D), the behavior described by Lundstrom et al. for neocortical pyramidal neurons [5]. How many cells fall on each side of zero depends on the leak rate, but which cells have the more negative orders does not (Section IV-F).

### C. The order shapes the response to fluctuating input

The test protocol, Noise 2, consists of three 3 s epochs of fluctuating current with increasing mean amplitude, separated by silent intervals (Fig. 3, top). Within each epoch the same 1 s noise segment is repeated three times, and the noise realization differs from that of Noise 1, so the protocol was not seen during training. Fig. 3 shows one fitted neuron from each regime. They were chosen to have similar firing rates and EVR. Under this noisy input the fitted models keep the behaviors of the step responses in Fig. 1: with a negative order the predicted rate decays within each epoch, with a near-zero order it stays constant, and with a positive order it builds up.

**Fig 3.**
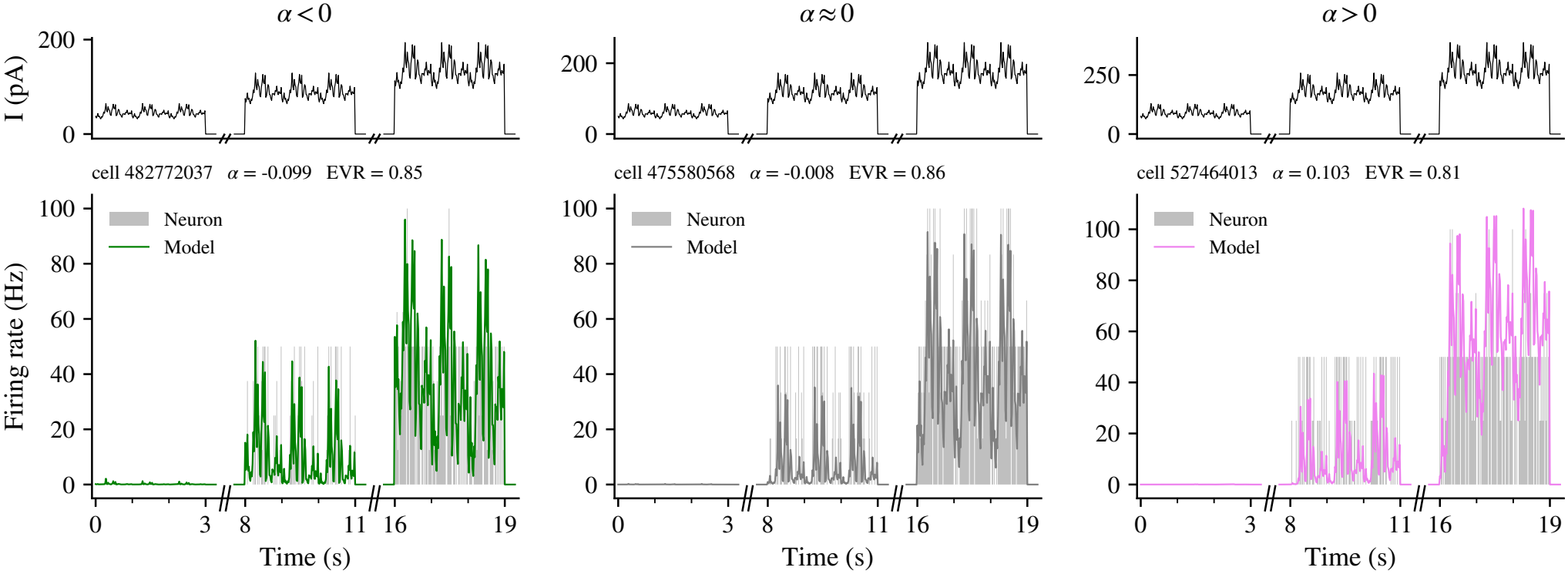
F-GFR predictions on the held-out Noise 2 protocol (20 ms bins) for neurons with negative (left), near-zero (center) and positive (right) fractional order. Top: injected current. Bottom: recorded firing rate averaged over the Noise 2 sweeps (gray) and model prediction (color). EVR is computed against the individual sweeps (Section III-B). The examples were chosen to have similar firing rates and EVR. Silent gaps between the three noise epochs are shortened.

**Fig 4.**
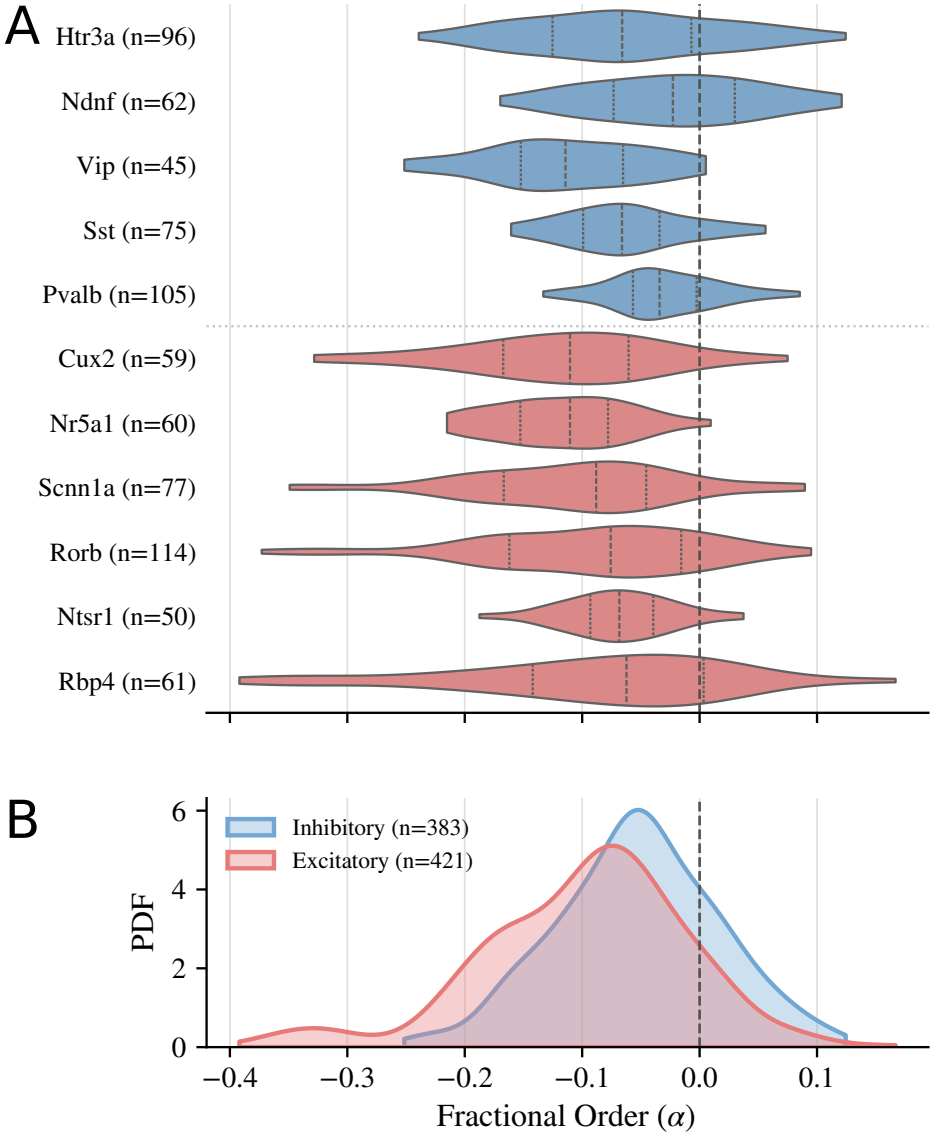
Fractional order by Cre line. **(A)** Distribution of *α* for each inhibitory (blue) and excitatory (red) Cre line; dotted lines inside the violins mark the quartiles and the dashed line marks *α* = 0. **(B)** Density of *α* pooled over the inhibitory and excitatory lines. Per-line outliers (beyond 2.5*×* the interquartile range) are not shown.

Because the same noise segment repeats three times within an epoch, we measure this behavior as the mean rate in the first repetition divided by that in the third, a ratio above 1 means that the rate decays, a ratio below 1 that it builds up. In the middle epoch the ratio is 1.59 for the model of the negative-order neuron (*α* = − 0.099; recorded neuron: 1.46), 1.04 for the near-zero neuron (*α* = −0.008; recorded: 0.94) and 0.59 for the positive-order neuron (*α* = 0.103; recorded: 0.90). The recorded positive-order neuron builds up its rate, although less than its model. Of the 51 cells with *α >* 0.08, 38 build up their rate in this epoch (median ratio 0.73, against 0.62 for their models). In the strongest epoch their recorded rates shift toward decay, and only 10 of these cells still build up (median ratio 1.14).

### D. The order separates excitatory from inhibitory neurons

Splitting the cells by Cre line (Fig. 4A) shows that excitatory neurons have the more negative orders. Excitatory neurons have a median order of −0.087 (87% of cells negative) and inhibitory neurons a median of −0.054 (77% negative); the pooled distributions differ significantly (Fig. 4B; Mann-Whitney *p* = 10^*−*11^). Every excitatory line is shifted toward negative orders, most strongly Cux2 and Nr5a1 (medians −0.113 and −0.110). Among inhibitory lines, Pvalb neurons, the classic fast-spiking non-adapting cells [19], form a narrow distribution close to zero (median −0.036), Ndnf neurons lie closest to zero (−0.023), and Vip neurons are the most negative (−0.114).

### E. Negative orders track spike-frequency adaptation

If negative fractional orders result in differentiation-like neuronal responses, they should reflect in firing rate adaptation. Indeed, the fractional order is negatively correlated with the Allen adaptation index in both classes (inhibitory: Fig. 5A, *r*_*s*_ =−0.54, *p* = 8 × 10^*−*29^, *n* = 358; excitatory: Fig. 5B, *r*_*s*_ =−0.61, *p* = 4 × 10^*−*42^, *n* = 393). The relation has a wedge shape: cells with *α* ≥ 0 almost never adapt, whereas cells with *α <* 0 range from weak to strong adaptation, so a negative order is necessary but not sufficient for strong adaptation. The correlation holds within 10 of the 11 Cre lines, weakest in Pvalb neurons, which barely adapt (*r*_*s*_ = −0.36); the exception is Vip neurons (*r*_*s*_ = −0.01). The fitted order, learned only to predict firing rates, thus recovers an independently measured electrophysiological property of the cells.

**Fig 5.**
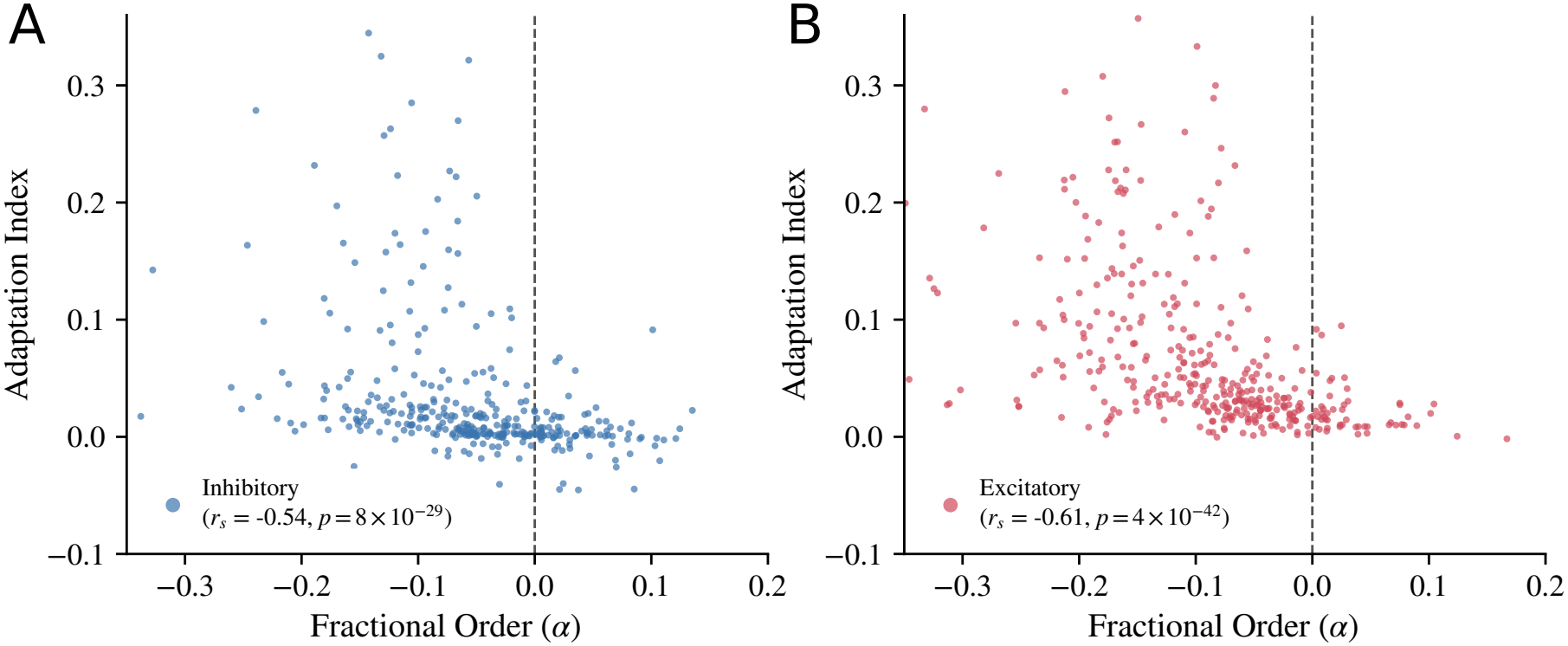
Fractional order against the Allen adaptation index for **(A)** inhibitory (*n* = 358) and **(B)** excitatory (*n* = 393) neurons. Legends give Spearman’s *r*_*s*_ and its *p*-value; the dashed line marks *α* = 0. A few points fall outside the plotted range.

### F. Robustness to the leak rate

Repeating all fits with *λ* = 0.05 and *λ* = 1 changed the absolute orders, which become more negative as *λ* grows (median *α* = −0.009, −0.068 and −0.082 for *λ* = 0.05, 0.5 and 1), but not their ranking across cells: on the 1,125 cells with EVR *>* 0.5 for all three values, Spearman’s correlation between the fitted orders is 0.83 between *λ* = 0.05 and 0.5 and 0.98 between 0.5 and 1. The difference between excitatory and inhibitory neurons (*p* ≤ 6 × 10^*−*11^) and the correlation with adaptation (*r*_*s*_ between −0.43 and −0.54 in inhibitory and between −0.53 and −0.61 in excitatory cells) held for all three values. The order is therefore best read relative to the leak rate: comparisons between cells are robust, whereas the fraction of cells on either side of zero is not. The main conclusion does not depend on *λ* either: for every value tested the fitted orders stay close to zero (median between −0.082 and −0.009; 81% to 97% of cells with |*α*| *<* 0.2), far from the leaky integrator at *α* = 1, so the fitted neurons remain near perceptron-like.

## V. Discussion

Our results show that cortical neurons are neither perceptron units nor leaky integrators, but occupy a fractional-order continuum around the perceptron limit. At the 20 ms resolution at which neurons communicate [16], [17], the best single fractional order for most cortical neurons is small, far from the first-order leaky integrator that underlies LIF and CTRNN units. The deviations from zero are small but systematic: excitatory neurons, and adapting neurons in general, sit further on the fractional-differentiator side. The derivative order is therefore not just a fitting parameter but a compact, interpretable descriptor of cell type, and it emerges from data rather than being chosen by the modeller.

For neuromorphic [20] and machine-learning systems this has two consequences. First, a network built from F-GFR units can learn, per neuron, where to sit between a perceptron and a leaky integrator, using the same backpropagation that trains its weights. Fractional spiking networks currently fix a single order *α ∈* (0, 1] as a hyperparameter shared by all neurons [11]. Our fits suggest that both choices miss the biological regime. Most cortical neurons have small orders, most of them negative and thus outside that range, and the order differs systematically between cell types. Learning *α* per neuron removes the need to choose it. Second, fractional-order operators map directly onto physical devices. Memcapacitors, circuit elements whose capacitance depends on the history of the applied charge or voltage [21], can be built with fractional-order dynamics that reproduce neuronal fractional dynamics [12], so the order learned in software could be realized by a single analog element.

### Limitations

F-GFR is still less accurate than GFR on average, on the neurons both models fit well. The order was fitted with a fixed leak rate, so its absolute value is defined relative to it, although the orderings and correlations hold across the leak rates tested (Section IV-F). The Cre-line analysis is restricted to mouse cells. The GL memory sum costs *O*(*M*) operations per step, which short-memory, recursive or FFT-based approximations [9], [11] could reduce, and an analog fractional-order element would remove altogether. Finally, F-GFR is a rate model: it predicts the trial-averaged firing rate in 20 ms bins, not individual spikes, so it cannot capture information carried by precise spike timing, synchrony or phase, the temporal-coding side of the rate-versus-timing debate [22]. For the same reason, a small order at this resolution does not rule out integration by the membrane on the millisecond scale of spike generation. A spiking version, in which the fractional state drives a threshold as in fractional LIF models [7], would be needed to address these questions.

## VI. Conclusion

A neuron model with a learnable derivative order turns the choice between perceptron units and leaky integrators into a parameter that can be measured. Fitted to 1,234 cortical neurons, the order stays small and mostly negative, is more negative in excitatory than in inhibitory neurons, and tracks spike-frequency adaptation, for every leak rate tested. The F-GFR neuron offers a three-parameter, differentiable and hardware-friendly building block that lets data, not convention, decide how much memory each artificial neuron should have.

